# MADDIE: A human-supervised language model workflow aids analysis and biological interpretation of untargeted metabolomics experiments

**DOI:** 10.64898/2026.12.12.773540

**Authors:** Hannah Heath, Britta De Pessemier, Lucas Patel, Crystal X. Wang, Kyungha Lee, Jeong In Seo, Andrés Mauricio Caraballo-Rodríguez, Megan R. Nelson, Jasmine Zemlin, Vincent Charron-Lamoureux, Kyo Bin Kang, Mingxun Wang, Alex Brito, Helena Mannochio-Russo, Rob Knight, Michael R. La Frano, Pieter C. Dorrestein

**Affiliations:** Skaggs School of Pharmacy and Pharmaceutical Sciences, University of California San Diego, La Jolla, CA, USA; Department of Pediatrics, University of California San Diego, La Jolla, CA, USA; Bioinformatics and Systems Biology Graduate Program, University of California San Diego, La Jolla, CA, USA; Medical Scientist Training Program, University of California San Diego, La Jolla, CA, USA; Department of Psychiatry, University of California San Diego, La Jolla, CA, USA; College of Pharmacy, Sookmyung Women’s University, Seoul, Republic of Korea; College of Pharmacy and Drug Information Research Institute, Sookmyung Women’s University, Seoul, Republic of Korea; Department of Computer Science and Engineering, University of California Riverside, Riverside, CA, USA; Independent Researcher, Santiago, Chile; Center for Microbiome Innovation, University of California San Diego, La Jolla, CA, USA; Department of Computer Science and Engineering, University of California San Diego, La Jolla, CA, USA; Shu Chien-Gene Lay Department of Bioengineering, University of California San Diego, La Jolla, CA, USA; Halıcıoğlu Data Science Institute, University of California San Diego, La Jolla, CA, USA; Hong Kong University of Science and Technology Jockey Club Institute for Advanced Study, Hong Kong University of Science and Technology, Hong Kong SAR, China; Salk Institute for Biological Studies, La Jolla, CA, USA; Collaborative Mass Spectrometry Innovation Center, Skaggs School of Pharmacy and Pharmaceutical Sciences, University of California San Diego, La Jolla, CA, USA; Department of Pharmacology, University of California San Diego, La Jolla, CA, USA

## Abstract

Untargeted metabolomics can reveal rich biology, but the complexity of analysis, annotation, and interpretation keeps it out of reach for non-experts. We created a human-supervised large language model skill that contextualizes data analysis around a user’s question, hypothesis, or project goal. Applied to public datasets, it recovered published biology, identified previously unreported patterns, and proposed testable hypotheses, all within hours and while flagging data limitations.

---

Untargeted metabolomics offers opportunities for biological discovery, but the volume and complexity of the data make analysis and interpretation challenging for experts and non-experts alike. Effective analysis and interpretation require integrating knowledge of mass spectrometry, data quality control (QC), biostatistics, chemistry, and biology. Because untargeted metabolomics projects differ in their goals, no single fixed analytical pipeline can serve them all. Therefore, flexibility in how data are interrogated is essential. Extracting meaningful insights can be time-consuming, sometimes taking months or even years, requiring researchers to navigate feature tables, molecular networks, metabolite annotations, and sample metadata while distinguishing biologically meaningful patterns from technical artifacts and confounded associations. Human-supervised large language model (LLM) workflows may help address these challenges by proposing and conducting appropriate QC and statistical analyses within the limits of available input files, identifying coordinated metabolic patterns relevant to the question being asked, contextualizing findings against existing biological knowledge, and generating testable hypotheses for follow-up.

Here, we present a human-supervised LLM workflow for analyzing and interpreting metabolomics data. The workflow is implemented as a skillset that integrates study metadata, assessment of data structure and QC, statistical analysis, molecular networking, repository-level evidence, and literature-supported interpretation. There is no single systematic way to interpret metabolomics data: interpretation is context-dependent, usually defined by the experimental setting and/or project goals. Even with the same project goal, human creativity often leads two investigators to ask different questions of the same data and make different discoveries. We built the skillset to preserve this flexibility while supporting analytical rigor through explicit, documented decisions rather than a fixed sequence of analytical steps. Each decision is explained, recorded in a decision log, and submitted for user approval, and findings identified as sensitive to particular analytical choices are flagged. The decision log documents how the analysis and interpretation were reached, supporting transparency, critical evaluation, and reproducibility. Because the skillset analyzes data in the context of a stated question, hypothesis, or project goal, it can support question-driven exploration as well as accelerate analysis. We ask whether the skill can recover established published biology and identify plausible biology and testable biological hypotheses not reported in the original publications.

The skill, named MADDIE (Metabolomics Assessment, Data processing, Discovery, Interpretation, and Education), is implemented as a set of natural-language instructions that guides the LLM through the analysis in two parts (**Fig. 1a**). In Part 1, MADDIE assesses data quality and study design, and recommends each processing and statistical step with its reasons using Broadhurst et al.^1^ and Dunn et al.^2^ QC guidelines, because different studies collect different levels of QC data. Rather than rejecting a study outright for limited QC, MADDIE flags how limited QC affects the results and their interpretation, while suggesting ways to improve QC in future experiments. The LLM completes a step only after the user’s approval. MADDIE also goes beyond library matches alone, interpreting annotations using known fragment information, neighboring network nodes, and ion forms and flagging experimental phenomena such as adducts or in-source fragments, carries this context into interpretation, and recommends follow-up analysis using chemical standards to confirm the identities of key features. In Part 2, MADDIE groups features that change together into patterns, tests them against the molecular network, the literature, and public data using MASST searches,^3^ proposes a hypothesis for each pattern, challenges that hypothesis itself before provisionally accepting it, and recommends a test. After this initial run, the user can continue the dialogue with MADDIE to explore the findings and identify additional patterns. Each decision, its rationale, and the supporting code are saved, so that users, ideally with expert input, can verify each result and rerun the Python or R code themselves. Because the workflow’s instructions are written in natural language rather than code, users can readily expand or adapt it to their own needs.

**Figure 1.**
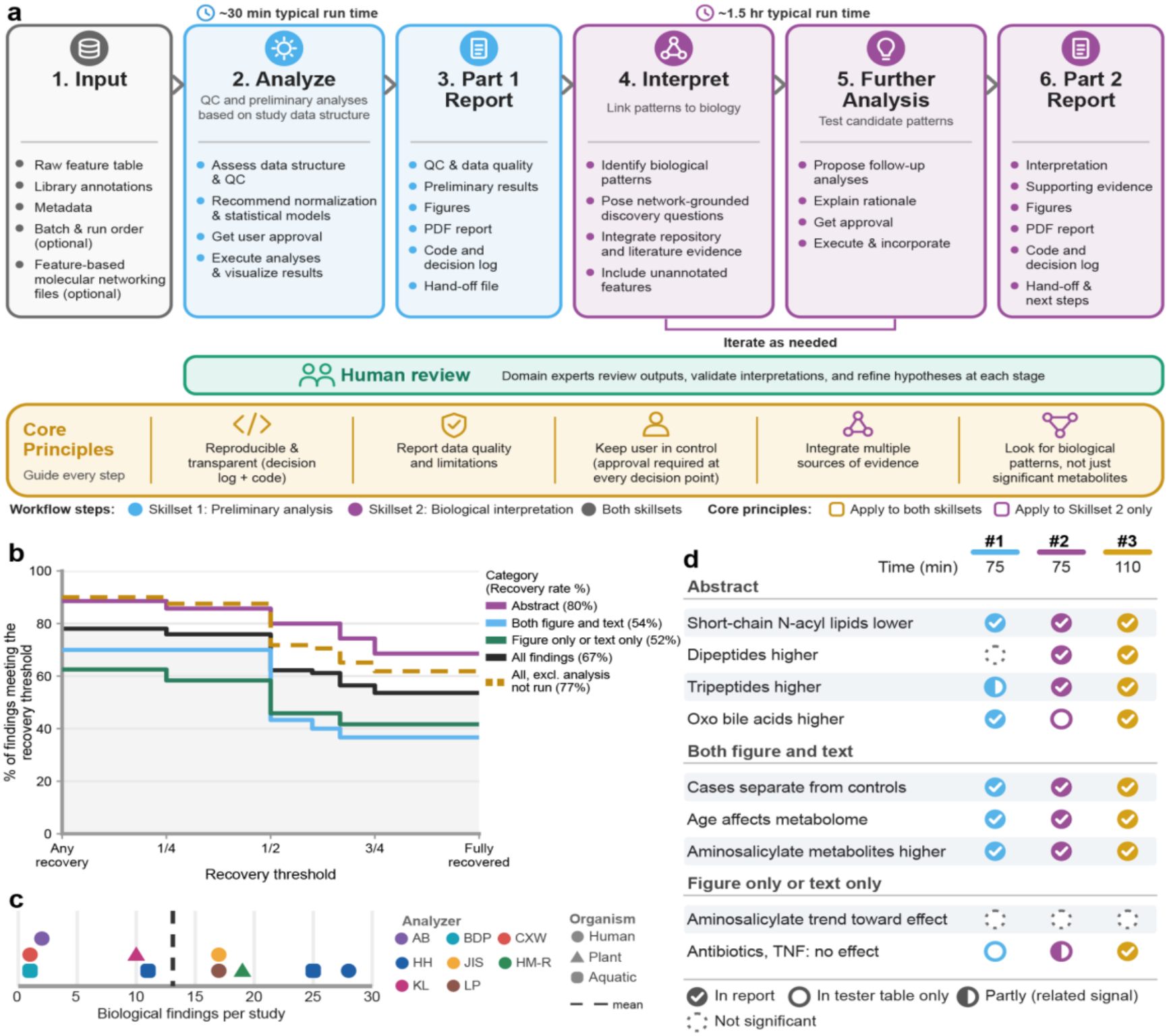
A human-supervised AI workflow for liquid chromatography tandem mass spectrometry (LC-MS/MS) metabolomics interpretation. **a.** Five-step workflow from raw feature table to report. **b.** Recovery of 89 published findings across 10 untargeted metabolomics studies. Findings were grouped by where they appeared in the original paper (abstract; both figure and text; figure only or text only). The black line shows all findings regardless of location, and the dashed line shows all findings except those requiring specialized analyses that were not run. The x-axis shows the recovery threshold, from any claim recovered to all claims recovered. Because many findings contained several distinct claims, partial recovery was quantified and visualized as fractions (e.g., 1 of 2 claims recovered = 1/2). The y-axis shows the percentage of findings meeting or exceeding the recovery threshold. Percentages in the key indicate the average recovery score for each group. c. Number of biological findings per study that were not reported in the original publication (131 total). Each point is one study, colored by the investigator who ran the analysis. The dashed line marks the mean (13.1). **d.** Findings recovered in three independent runs on the Kvitne et al. inflammatory bowel disease (IBD) dataset.^6^ Higher indicates higher in cases versus controls. Half-filled circles indicate related but not fully recovered signals: #1 tripeptides, a higher peptide network not stated as tripeptides; #2 antibiotics and tumor necrosis factor (TNF) inhibitors, with TNF inhibitors reported as having no effect and antibiotics (n = 3) too small to assess. Time is the hands-on time per investigator in minutes, from trigger of skillset to handoff file generation.

Flexible, question-driven analysis requires that multiple methods be explicitly chosen, including statistical testing, filtering, and normalization. These choices affect the results. LLMs can draw on a broader range of statistical methods, including false discovery rate assessments, than a single human analyst typically has at hand, which can help the LLM recommend an approach suited to the data or perform sensitivity analyses across multiple methods (while correcting for multiple hypothesis testing). When the user chooses or overrides a specific method among the suggested options, the model states that method’s limitations and carries them into how the resulting finding is interpreted. Human supervision does not remove the influence of these choices, but makes each one explicit, reviewable, and revisable (with a log of all revisions) rather than implicit.

To evaluate the skillset’s ability to recover published findings, we selected 10 published untargeted metabolomics papers spanning human,^4–8^ plant,^9,10^ and aquatic biology.^11–13^ The initial prompt asked MADDIE to perform the same group comparisons as the original study, without providing the publication. After a two-hour analysis period, three expert reviewers compared MADDIE’s outputs with findings extracted from the original publications. The mean recovery score was 67%, using a scoring scheme that accounted for partial recovery and the location of each finding in the original publication (**Fig. 1b**, **Supplementary Table 1**). Recovery was higher for findings in the original abstract (80%) than for those in the main text or figures (52-54%). Over half of the unrecovered findings required specialized analyses beyond a first pass, such as dispersion tests, pairwise permutational multivariate analysis of variance (PERMANOVA), or bile acid ratios, and excluding these specialized analyses raised recovery from 67% to 77%. These types of specialized analyses are outside of the scope of the skillset, but can be supplied by additional human prompting in the existing Claude user interface. For example, Sparagon et al.^12^ included a dispersion analysis that the skillset did not initially perform. However, upon human prompting, the analysis was accurately reproduced,^14^ highlighting the importance of human guidance in the workflow.

Several factors likely contributed to the 67–77% recovery rate. First, MADDIE was designed to provide an initial analysis and biological interpretation, not to reproduce published findings exactly; some differences between MADDIE and the original results are therefore expected. Second, most datasets were reprocessed using Everything Bagel,^15^ a new feature-finding tool that was not used in the original studies. To examine the potential impact of reprocessing, we looked more closely at the recovery scores for two of the ten studies that used their original processed data rather than Everything Bagel-processed data. Recovery across all findings was 84.8% and 83.9% for these two studies (Mannochio Russo et al.^13^ and Oosterwegel et al.^8^, respectively). When findings requiring specialized analyses were excluded, the recovery increased to 93.7% and 89.7%. These higher recovery rates suggest that differences between Everything Bagel–processed and originally processed data partly account for the lower recovery observed across all ten studies and do not necessarily reflect limitations in MADDIE’s capabilities.

Per study, we also found an average of 13 data patterns (median 14, range 1 to 28) not reported in the original papers (**Fig. 1c**, **Supplementary Table 2**), demonstrating the skillset’s ability to aid in the recovery of known biology and also recover additional statistically driven data patterns that may lead to new biological hypotheses.

To test user reproducibility, we asked three investigators to independently use the skillset to investigate a published pediatric case-control IBD cohort.^6^ None of these investigators were involved in the original publication. All three investigators recovered the extracted findings as published, including case-control separation in the fecal metabolome, depletion of short-chain *N*-acyl lipids, and shifts in discriminant bile acids. Two further findings, tripeptides and antibiotics or tumor necrosis factor (TNF) inhibitors, were only partially recovered (**Fig. 1d**). The aminosalicylate PERMANOVA trend significance could not be recovered, likely because the published association was itself only a trend rather than a significant effect (PERMANOVA F = 1.3, p = 0.069), and all testers found it non-significant (p = 0.18–0.69). This is not a failure of reproducibility so much as a limit of the original signal: a borderline effect in the source data would not be expected to reliably replicate. Each investigator finished in an average of 86 minutes (**Supplementary Table 3,** reports provided in Zenodo^16^), during which the skillset screened 12,642 MS/MS features in 866 molecular families, applied 24 statistical methods (120,973 per-feature fits), identified 13 patterns, consulted 11 publications, and returned 10 hypotheses, each with a proposed test. For comparison, the original authors’ full process, from analysis through drafting the manuscript to principal investigator (PI) review, spanned October 11, 2024 to April 21, 2025.

Beyond simple results recovery, the skillset expanded on Kvitne et al.’s finding of depleted short-chain *N*-acyl lipids^6^ by showing that the loss was selective. It affected conjugates of amino acids with neutral side chains (Leu/Ile, Phe, Tyr, Met) but not those with charged side chains (Lys, Arg, His, Glu) (**Fig. 2a**). This selective loss was likely originally not described because a human typically does not look at non-significant data patterns. The skillset proposed that this charge-dependent pattern may reflect microbial conjugating enzymes or transporters that favor neutral amino acids, and the loss of the taxa that carry them, rather than a general shortage of substrate (**Fig. 2b**).

**Figure 2.**
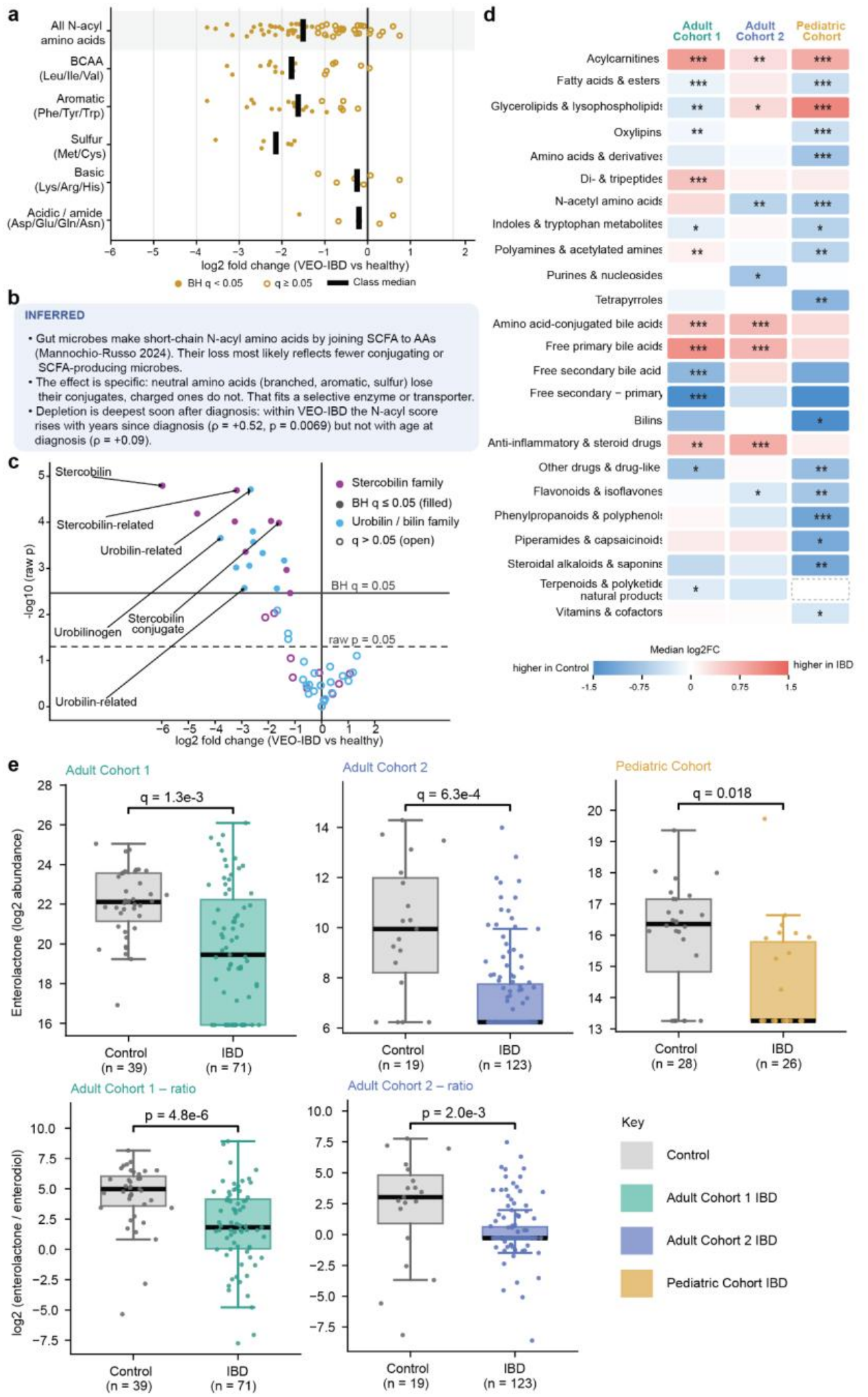
Biological findings not reported in the original study. **a.** Log2 fold change (VEO-IBD vs healthy) of individual *N*-acyl amino acid features, grouped by amino acid head group. **b.** Skillset-generated interpretation of panel A (truncated; full text on Zenodo^18^). **c.** Volcano plot of features in the stercobilin (orchid, n = 17) and urobilin/bilin (blue, n = 23) molecular-network families, with annotated features labeled with arrows. **d.** Median log2 fold change (IBD − control) by compound class in three IBD cohorts. Asterisks, [*, **, ***: q < 0.05, 0.01, 0.001]; dashed box, [class not detected]. **e.** Enterolactone abundance (log2) and enterolactone/enterodiol ratio in IBD and control stool. Boxes show median and IQR, whiskers extend to 1.5 × IQR, and points are individual samples.

The skillset also showed limitations in distinguishing biological associations from confounded relationships. It reported that *N*-acyl amino acid depletion was most pronounced soon after diagnosis (**Fig. 2b**). While technically a statistically true pattern, human expert review found years since diagnosis to be collinear with age (ρ = 0.94), making it difficult to distinguish an effect of diagnosis timing from age-related differences. This illustrates how statistically supported patterns can be misleading when interpreted without considering the underlying study design and relationships among variables. Biological interpretation therefore still requires expert assessment and an understanding of the data.

To support this oversight, we separated Part 1 from Part 2 and provided reports for users to review, allowing them to identify potential errors in the skillset’s analyses and interpretations (**Fig. 1a**). Additional safeguards include a decision log, sensitivity flags, the skillset’s self-challenge of its own hypotheses, and statements indicating the depth of literature retrieval (e.g., whether only an abstract or the full text was available). These features make the analytical process and its limitations more transparent, but do not eliminate the need for human review. Ultimately, statistical validity and biological validity are distinct: even a statistically robust result requires independent biological evidence before it can be considered a discovery.

LLM-assisted interrogation of the molecular network also revealed lower reduced bilins in patients with very early-onset inflammatory bowel disease (VEO-IBD) in two investigators’ runs (**Fig. 2c**). The original paper reported lower stercobilin; the skillset extended this to urobilinogen and additional unannotated bilin-like features. LLM analysis linked this pattern to metagenomic literature showing reduced prevalence of the bilirubin-reducing enzyme BilR in IBD and neonatal populations,^17^ and proposed shotgun metagenomic analysis of BilR to test whether altered microbial activity explains the lower bilins. It also recommended follow-up LC-MS/MS analysis using bilin chemical standards to confirm annotations. Connecting a metabolomic observation to independent evidence and a testable follow-up would otherwise require substantial time reviewing literature and prioritizing hypotheses, but here it was done in an average of 86 minutes.

Given the speed of the workflow, we next tested whether it could identify shared disease-associated signals across multiple studies. We analyzed three case-control IBD cohorts: two adult^19^ and one pediatric^6^ (**Supplementary Table 5**). During QC, the skillset flagged that all Adult Cohort 2 controls ran on one plate and recommended sensitivity analyses, highlighting not only how this tool can catch common QC issues, but also how it can be utilized to inform users how to improve future experiments. It identified elevated acylcarnitines and reduced secondary bile acids across studies (**Fig. 2d**), consistent with published IBD reports, and, beyond these known patterns, lower enterolactone in all three studies (**Fig. 2e**), which the original studies did not report. Its precursors, secoisolariciresinol and enterodiol, did not differ, but the enterolactone/enterodiol ratio was lower in both adult studies, suggesting reduced microbial conversion rather than lower dietary intake alone. When prompted, it proposed loss of lignan-converting microbial communities that may overlap with those involved in bile acid dehydroxylation and bilirubin reduction. However, in keeping with the core principle of communicating data limitations, it cautioned that this remained a hypothesis because dietary intake was not recorded.

The full three-cohort analysis took about 6 hours. Comparisons of this kind are rarely attempted, because each cohort needs its own quality control, statistics, and literature review. Most of the 6 hours was spent by humans reading the output. Together with Everything Bagel,^15^ which takes raw files to a feature table, library annotations, and molecular network, the skillset takes a set of public studies from raw data to referenced, testable hypotheses within a working day. After EB feature finding, MADDIE reanalysis of the 15 studies in this paper took 25.6 hours to complete, with an average of 98 mins per single-study analysis (**Supplementary Table 1 and 3**).

In our hands, analysis is no longer the slowest step. Reading, evaluating, and experimentally testing the output consume the most time. Expert review remains essential, as the confounded finding above shows, and the decision log and sensitivity flags keep the analysis auditable and make unsupported claims easier to catch, even as the questions asked of the data change. By pairing a human-directed question with a system that assembles its own analytical and literature-search workflow, this approach turns computational analysis from a fixed pipeline into an interactive form of scientific reasoning, one that could extend to other data-intensive fields beyond metabolomics.

## Methods

### Skillset design

The skillset turns a large language model into a staged, auditable workflow for interpreting untargeted LC-MS/MS metabolomics data processed with GNPS2 Everything Bagel workflow,^15^ though data processed using other tools is also accepted. It is packaged as one Claude skill called MADDIE (“Metabolomics Assessment, Data processing, Discovery, Interpretation, and Education”) made of a router file (SKILL.md) and four reference files. The skill runs only when a user uses the phrase “MADDIE” (not capitalization-sensitive). The router reads a stage’s reference file only when that stage starts.

| **Stage** | **Reference file** | **What it does** | **Input files** | **Output files** |
|---|---|---|---|---|
| 1. Data retrieval | 01_eb_file_finder | Finds and fetches the outputs of a GNPS2 Everything Bagel (EB)<sup>1</sup> task: quantification table, consensus MS/MS, library annotations, network files, metadata, and task parameters. It tries a GNPS2 MCP connector tool first, then a browser route, then asks the user to attach the files. | Prompt, Everything Bagel task id or feature table, metadata, annotations, and optional sequence list and molecular networking files |  |
| 2. Part 1 | 02_part1_prelim_analysis | Preprocessing, quality control (QC), and first-pass statistics. | Feature table, metadata, annotations, and optional sequence list and molecular networking files | Part 1 handoff package: user input files, PDF report, figures, code, per-feature results tables, decision log |
| 3. Part 1 report | 04_report_building (Part 1 mode) | Technical report of preliminary analyses steps and QC figures with no biological interpretation. |  | Part 1 PDF report |
| 4. Part 2 | 03_part2_biological_interpretation | Biological interpretation. Starts only when the user asks for it. | Part 1 handoff package | Part 2 handoff package: PDF reports, hypothesis record, figures, tables, code |
| 5. Part 2 reports | 04_report_building (Part 2 mode) | Generates a short main report and a full report. |  | Two version-numbered reports |

#### Part 1: Preliminary analysis

Part 1 is technical only. Required input files are a raw feature table, library annotations, and metadata. While the examples in this paper utilize raw feature tables generated using Everything Bagel,^15^ feature tables from other processing software, or tables already filtered and normalized upstream (e.g., by a core facility), can also be used; the skillset records which steps were performed upstream and does not repeat them.

Recommended inputs are molecular network files (for improved analysis and interpretation of unannotated features) and batch information, run order, the names/feature IDs of internal or reference standards, or pooled samples for appropriate quality control (QC). If any of these pieces of information or required files are not provided, the skillset will ask if this information is available and provide information regarding the limitations of not providing these inputs (e.g., lack of run order means retention time drift cannot be analyzed). These requests, and the report’s notes on missing QC information also serve to educate users about metabolomics best practices.

In addition to the input files, the user must state their desired group comparisons and overarching biological question (e.g., “Compare cases with controls. I want to understand what features are different in people with IBD to learn more about IBD pathophysiology.”). Interpretation depends on this context: detailed metadata on the study design (e.g., diet, sampling times, sample handling) and a clear statement of the study aims allow the skillset to choose appropriate models and recognize confounders. When such information is missing, the skillset requests it and notes the resulting limitations.

##### Decision rules

The rules below are those of version 4.3. The skill holds no fixed pipeline, no universal thresholds, and no fixed order of steps. For each decision it follows one loop: assess the data, detect whether the issue applies, recommend an option, explain what it assumes, let the user choose, run the choice in code, check that it ran as specified, and record it. It never changes a method, removes a sample, or restores a filtered feature without saying so and asking. Every processing choice is treated as an assumption, and a finding that depends on one choice is labelled as sensitive to it.

##### Data quality

Pooled quality control samples are used to measure reproducibility and to clean the data, following Dunn et al.^2^ and Broadhurst et al.^1^ recommendations. A quality status (good, acceptable with limitations, concerning, or insufficient information) is always reported with the numbers behind it, even when no quality control samples exist. Commonly used cut-offs for quality control variability, such as 20% or 30%, are shown as candidates and not applied as fixed rules. The skill shows the distribution, reports how many features remain at each candidate, checks whether high variability sits mainly in low-abundance features, and asks the user to confirm. It then checks whether the removed features cluster in one chemical class or sample group.

##### Split features

Two rows within 5 ppm and 0.1 min are proposed as one compound only when both have tandem mass spectra with a cosine of 0.7 or higher, the chromatograms fit one shifting peak, and the library names do not conflict. Mass and retention time alone are never enough.

##### Batch and drift

The skill checks before it corrects. A feature counts as affected when the batch explains at least 14% of its variance in the pooled quality control samples (q below 0.05). Correction is recommended when 10% or more of eligible features are affected, offered between 2% and 10%, and skipped below 2%. The correction is the quality control based robust spline correction of Dunn et al.,^2^ applied as set out by Broadhurst et al.^1^ For each feature and batch, a smoothing spline is fitted to the pooled quality control signal against injection order, each injection is divided by the fitted trend, and batches are aligned on their quality control medians. The reference implementation is QC:MXP.^20^ The skill uses its own Python implementation, which agreed with QC:MXP on one dataset (median Spearman 0.996 across 301 features) and is not QC:MXP. The check thresholds and the scoring on quality control injections held out from the fit are specific to this skill and were calibrated on that one dataset.

##### Filters

No universal blank ratio is imposed, and a feature is not removed only because it appears in a blank. Every prevalence recommendation carries a warning that rare features such as drugs, dietary markers, and exposures can be lost. Features concentrated in a metadata subgroup can be rescued if they exceed what random groups of the same size would give. Zeros and missing values are not assumed to mean the same thing.

##### Normalization

The skill does not recommend a method in advance. It compares several candidates, including no normalization, using diagnostics fixed before group results are seen, makes a recommendation based on these results, and the user picks. A method named by the user is applied as stated and the comparison is run as a sensitivity check. A table that is already normalized is not normalized again.

##### Outliers, statistics, and covariates

No sample is excluded on the basis of a single plot. The statistical question and the design (independent, paired, repeated or nested) are fixed before a test is chosen, and technical replicates are not treated as independent samples.

Results report effect size, direction, raw and corrected p values. Covariates are chosen by their role, variables on the biological pathway are not adjusted for by default, and a finding that disappears after adjustment is reported as possibly explained by that covariate. Outliers are flagged, and a recommendation is made to exclude or retain these outliers along with an accompanying explanation of this recommendation. The handling of outliers is a decision ultimately left up to the user.

##### Nothing is lost

An unfiltered table goes through the same steps in parallel, and a final review lists removed features that look important. The user is then prompted to decide whether these flagged features should be added back into the main filtered table.

The skillset then produces a report, which documents the decisions and statistical results of Part 1, without biological interpretation. The report opens with the user’s input prompt, the files supplied, and a plain-language summary of the question asked, the main findings, the confidence warranted, and the recommended next step. The report also includes sections on study design, the decision log (each decision attributed to the user, a user-approved recommendation, or a skillset rule), QC and internal-standard assessment, batch and drift evaluation, normalization comparison, filter flow for the filtered and unfiltered tables, molecular-network summaries, multivariate diagnostics, statistical results and sensitivity analyses, and a review of removed and flagged features. Analyses that could not be performed, such as drift correction without pooled QCs, are reported with the reason. The report closes with limitations, open items awaiting user decisions, and recommended next steps requiring approval.

Alongside this PDF report, the skillset also produces a handoff zip file, which includes: input files from the user, per-feature results, processed tables, figures, the decision log, analysis code, and the PDF report.

#### Part 2: Biological interpretation

Part 2 starts from the Part 1 handoff package and does not alter it. The skillset provides a table of all emerging patterns, which the user reviews and then selects which patterns to investigate further.

Emerging patterns are selected by screening single features and pre-specified families (network components, chemical classes) against four evidence tiers. The evidence tiers are false discovery rate (FDR; q below chosen threshold), raw p < 0.05 for single features, raw p < 0.1 for family trends, and directional coherence. Signals (features or families that meet an evidence tier) that move together are defined as one emerging pattern. The skill looks for coordinated change within and across molecular families, uses unannotated features as evidence through their network context, and tests chemical classes at broad and narrow levels (for example all acylcarnitines, then oxidized acylcarnitines).

Before interpreting, Part 2 reviews what filtering removed. Together with the emerging patterns, it answers three questions about the molecular network against the user’s first prompt: what is most interesting for the question asked, what is most unexpected, and what is interesting but outside the user’s question. Families are defined before their results are seen and the number of families tested is reported. Raw p-values are always shown next to corrected ones. Technical causes such as adducts, in-source fragments, and contaminants are ruled out before a network finding is called unexpected.

The user then selects which patterns to pursue for further analysis. At this point, the skillset investigates the molecular network for evidence supporting or challenging the pattern, generates a hypothesis, searches for online literature relevant to the hypothesis, formulates challenges to the hypothesis, then proposes follow-up analyses that can be conducted to verify or reject the hypothesis. These follow-up analyses include statistical tests, as well as utilization of the tools listed below. The user then approves the follow-up analyses or recommends alternative ones, and the skillset executes these analyses and uses the results to refine the hypotheses.

##### Tools and how to cite them

The skillset calls public tools during the analysis, and users should cite each tool that the skillset used for their results. Network analysis and library matching run on GNPS2, so GNPS^21^ and feature-based molecular networking^22^ should be cited together with GNPS2. Tandem mass spectrometry pattern searches use the Mass Spectrometry Query Language^23^ and multi-step MassQL.^24^ Spectral searches against reference data use microbeMASST,^25^ tissueMASST,^26^ and fast spectral search.^21,27^ Exposure and diet readouts use personalcareMASST, DrugReadouts,^28^ and FoodReadouts,^29^ and conjugate searches use the Conjugated Metabolome Explorer.^30^ Feature tables come from Everything Bagel^15^ or from MZmine.^31^

This process is iterative, and is repeated as many times as the user wishes for as many patterns as the user is interested in. These findings are organized into PDF reports.

The report opens with the user’s input prompt and a plain-language summary of key results. Each finding has its own section in the PDF report, which includes one or more figures, and explanation of these results tagged as Observed (a direct result), Inferred (an interpretation supported by the data and literature) and Speculative (a hypothesis not tested here). Each section includes an interpretive schematic and a note on why the finding is useful within the context of the user’s biological question. The report closes with limitations, contradictory evidence, next tests with the result that would support or reject each hypothesis, testable predictions, and a source table. Every cited source is listed with its access level (e.g., the AI was only able to access the abstract and not the full text). Two PDF reports are generated: a main and a full report. The main report is a short (∼12 pages), decision-oriented version focusing on key results only. The full report, which tends to be 20+ pages long, holds the same findings plus additional supporting details and null results.

When the user decides the analysis is complete, the Part 2 handoff zip file is generated: PDF reports, processed tables, figures, analysis code, and the decision log.

Analysis (part 1) and interpretation (part 2) are performed as separate stages, so Part 2 cannot change the Part 1 workflow without the user’s approval. Because Part 1 is not biology-focused and does not conduct biological literature searches, this means the preliminary results are not biased by prior publications.

### Skillset development and versions

H.H. wrote and revised the skillset between September 1 and November 11, 2026 as plain-language instructions that the model reads at run time. Of the datasets included in our analyses, the pediatric IBD cohort (MSV000097610)^6^ was the only one used for initial development of the skillset. Other datasets included in this paper were not used at any point during skillset development.

Skillset version 3.0 and 4.3 were utilized for the analyses in this paper. The pediatric IBD analysis by three investigators was run using skillset version 3.0. After this, minor updates were made and skillset version 4.3 was used to generate the data utilized in Figure 1B and Figure 2D and 2E. The minor updates include: short “how to read” descriptions under each figure, showing all emerging patterns instead of the top 5-10, including an option for batch correction, and adding prompts to the reports. Upon publication, the skillset was updated to version 4.4, where the only edit was to update the skillset name and trigger phrase to “MADDIE” and add references for specific QC methods^1,2,32^ and GNPS2 tools.^25,26,28–30^

The skillset version used for each analysis is included at the top of each PDF report, all available in Zenodo.^16^

### 10-study analysis

Untargeted metabolomic studies were selected to include a mix of human, plant, and aquatic animals, as well as a mixture of study design complexity (e.g., cases vs controls, longitudinal studies, multi-matrix studies, data acquired in both positive and negative mode). Investigators selected their studies with the following instructions: Selected studies were required to be published, with publicly available metadata and untargeted MS/MS data. Studies without published feature tables and library annotations were re-processed using the Everything Bagel workflow.^15^

Investigators were instructed to identify the key group comparisons performed in the published paper, then prompt the AI skillset to perform these same comparisons. The investigators were instructed not to provide the original paper to their AI.

GNPS2 job links, key analysis methods, as well as information on the skillset version used, the LLM used, and the investigator per study, are provided in **Supplementary Table 4**. The majority of investigators utilized Claude, with two investigators using ChatGPT and Perplexity.

Two co-authors, H.H. and B.D.P., read the 10 studies and extracted the findings reported in each paper. Findings were first extracted by H.H., then verified and edited by B.D.P. Each finding was classified by where it was reported in the paper: the abstract, both a main figure/table and the main text, the main text or a main figure/table only, or the supplement only. Only untargeted metabolomic findings were included. Findings that required metadata unavailable for re-analysis were excluded. Because the studies were re-processed and spectral libraries have grown since publication, causing annotation discrepancies, we also excluded findings focused on individual metabolites and retained those describing broad class-level changes and overall metabolome patterns (e.g., group separation and diversity). Class prediction results (e.g., SIRIUS, CANOPUS, etc) were also excluded, as these predictions were not re-generated for re-analysis.

To assess whether the AI-generated analyses recapitulated the conclusions of the original studies, we benchmarked each report against the findings of its source publication. Three metabolomics experts (A.B., H.M.-R., and M.R.L.) independently reviewed the AI-generated PDF reports, each blinded to the others’ assessments, and scored every finding in a shared tally sheet. A finding was scored “Y” if it was reported in the PDF report. If it was absent from the report, the reviewer searched the underlying raw AI results tables. It was scored “Table only” if it appeared in a results table, and “N” if it appeared in neither. If results were only partially recovered, reviewers wrote which were recovered and which were not. Expert review results are available in **Supplementary Table 1**.

Because many findings contained several distinct results, we quantified partial recovery. For each finding, we counted the number of distinct results to recover (for example, a finding naming three bile acid classes contains three results) and the number recovered, according to the majority of the three reviewers’ ratings and notes. Table-only recoveries were counted as recovered, and findings with no recovery scored zero. These counts were drafted from the reviewers’ notes and verified by H.H. The score for each finding was the number of results recovered divided by the number of results to recover. We report the mean score across all 89 findings from the 10 studies, weighted by where each finding was reported (abstract = 3, both figure and text = 2, figure only or text only = 1), so that findings the authors emphasized counted more. We also categorized each finding with no recovery by cause, using the reviewers’ notes: analysis or variable not run (including specialized analyses not requested in the initial prompt and variables not supplied), opposite signal, or not stated in the report/pattern mismatch.

To assess whether an AI finding was new, we compared each finding in the skillset’s PDF reports (Part 1, Part 2 main and Part 2 full) with the original publication. A finding was counted as not reported if it was absent from the text, figures and supplementary material of the original publication. Findings that the publication reported in part were counted as reported, as were class-level findings that could be derived from its supplementary tables. We did not systematically check whether these findings are reported elsewhere in the literature. Findings that appeared only in the chat transcript or raw results tables were not counted. Findings about measurement, labeled as “technical results,” (batch effects, QC statistics) were excluded. Scoring was done with Claude agents and checked by H.H. and K.L. The results of the analysis are available in **Supplementary Table 2**.

### Pediatric IBD analysis by three investigators

The pediatric IBD cohort (MSV000097610)^6^ was selected for analysis by three investigators. To do this, feature finding and annotation was performed using the Everything Bagel workflow in GNPS2 using a tiered annotation system to increase annotation confidence. Six jobs were run using different spectral libraries, ranked from highest to lowest confidence: (1) authentic standards or experimentally validated compounds^33–47^ (https://gnps2.org/status?task=cdeb93e2e64448d6868b246dddc1d2d4), (2) the community-curated GNPS library^21^ (https://gnps2.org/status?task=69cde80299224ead89c43cef828f1a8a), (3) computational or multiplex libraries with molecular formulas assigned and/or verified by standards (https://gnps2.org/status?task=3d3731fbd5a246bfbb99af961befd6e6),^48–52^ (4) multiplex synthesis libraries with less structural verification^53^ (https://gnps2.org/status?task=e6047bf9695b470091d4abd8f58422d6), (5) less confident computational libraries (e.g., less molecular formula assignment and not verified by standards)^28,54,55^ (https://gnps2.org/status?task=c1afa5fa9df24483a72ab655f0e9c00c), and (6) the predicted conjugate library^56^ (https://gnps2.org/status?task=bf5b576ee4a24e8d9419c0693447a863). Hierarchical annotations were then assigned, with annotations from high confidence libraries assigned first and lower confidence library annotations assigned to remaining features.

The resulting annotation table, as well as the metadata sheet and the Tier 1 Everything Bagel job, were supplied to Claude to perform the analysis in Figure 1C and Figure 2A-C. Three investigators ran this analysis independently using skillset version 3.0. All investigators were provided the same input files and the same prompts for part 1 and part 2. Each tester used Sonnet 5.5, with Claude paid plans as follows: $20/month (tester #1, B.D.P.), $100/month (tester #2, L.P.), and $20/month (tester #3, H.H.).

The chat transcript and handoff files (including input files and input prompts) are available in Zenodo.^57^

### Multi-study IBD analysis

Three case vs control IBD studies were selected for the multi-study analysis. These studies were selected because they had publicly available LC-MS/MS data and metadata. The Pediatric IBD cohort was included in the 10-study analysis (L.P.’s analysis), as well as the follow-up three-investigator analysis described above. The other two IBD studies, MSV000098724^19^ and MSV000084775, were re-processed using Everything Bagel.

Library annotations were performed using LiBRA (<u>LiBRA - Library-Based Ranking of</u> <u>Annotations</u>), which utilizes a hierarchical annotation system, in which high-confidence spectral libraries (e.g., libraries generated using metabolite standards) are prioritized over lower-confidence spectral libraries (e.g., computationally generated libraries). The same process was used for the Pediatric IBD cohort as described above, but it was applied manually because LiBRA was still in development when that dataset was reprocessed. Final library annotations are available in Zenodo.^58^

All three GNPS2 task IDs and associated metadata and library annotations were provided to the AI skillset (skillset version 3.4, Claude Desktop, Sonnet 5.5) and asked to find similarities between the studies, as well as key differences that help shed light on IBD pathophysiology. Upon user approval, data analysis was performed separately for each of the three studies, with key methods included in **Supplementary Table 5** below.

The chat transcript and handoff files (including input files) are available in Zenodo.^58^

### Figure generation

Figures were re-created using the results generated by the skillset. This was done to ensure standardization of color palettes and group names, as original AI figures were generated by different investigators. The code for these figures is available in GitHub: hannahheathomics/MADDIE

### Special Considerations

During beta-testing, users provided feedback on items they considered important for obtaining optimal results from the skillset. These are listed below:

- The skillset favors broad patterns over single metabolites. Broad patterns involving changes in features of the same classes or metabolic pathways are highlighted in PDF reports, while single metabolite changes typically are only reported in the results tables. If a user is interested in specific single metabolites (e.g., acetaminophen, a specific plant metabolite, etc), then this should be stated at the beginning during prompting. Otherwise, the user can enquire about individual metabolites during biological interpretation.
- Provide as many of the optional input files as possible and provide relevant background in your input prompt. The skillset can only interpret the data in the context it is given, so describing the study design, sample groups, relevant covariates (e.g., diet, timing of sampling) and the aims or hypotheses of the study at the start improves model choice and interpretation.
- The skillset will never tell you that the analysis is completed. The end of the analysis is user-defined, so don’t wait for the skillset to say it is done. Otherwise, the skillset will instead continually propose new analyses and questions to ask and the user will never finish.
- When the skillset provides the list of emerging patterns, it is recommended to select fewer than 5 patterns at a time to pursue. While the AI is capable of processing more than this, users mentioned that it can be an overwhelming amount of information to process. Because user comprehension is essential for informed approval of follow-up analyses, limiting the number of patterns presented at one time is therefore advisable.
- Check all results. Because the skillset is AI-based, its statistics and interpretations can contain errors and must be verified by the user, ideally with review by a metabolomics expert or biostatistician. The Python or R code used for each analysis is included in the handoff package so that results can be rerun and confirmed independently.
- The QC filters and prevalence filter recommendations tend to lean very conservative: The recommendations are often high (e.g., filter out features that are in less than 70% of samples), and so may not be relevant to the user. Ensure these filters make sense for your dataset. If you aren’t sure, ask it to test multiple filters and tell you the pros and cons of each. This will take extra compute time, but is helpful for those who might not have a strong understanding of data filtering.

## Data Availability

All data, including chat transcripts, handoff files, PDF reports, skillset-generated code, and skillset input files are available in Zenodo: https://zenodo.org/communities/ai_bio_skillset_hheath

The skillset itself is available in GitHub: <u>hannahheathomics/MADDIE</u>

## Code Availability

All skillset-generated code is available in Zenodo in the handoff zip files for each respective study: https://zenodo.org/communities/ai_bio_skillset_hheath

Code created for figure generation is available in GitHub: https://github.com/hannahheathomics/metabolomic_biological_interpretation_skillset

## Acknowledgments

L.P. is supported by NIH/NIGMS T32GM007198 and NIH/NIA F30AG094275. P.C.D. is supported by NIH/NIDDK U24DK133658. K.B.K. and K.L. were supported by a National Research Foundation of Korea (NRF) grant funded by the Korean Government, MSIT (RS-2024-00411768). K.L. was also supported by an NRF grant funded by the Ministry of Education (RS-2025-25424053).

## References

1. Broadhurst, D. et al. Guidelines and considerations for the use of system suitability and quality control samples in mass spectrometry assays applied in untargeted clinical metabolomic studies. Metabolomics Off. J. Metabolomic Soc. 14, 72 (2018).

2. Dunn, W. B. et al. Procedures for large-scale metabolic profiling of serum and plasma using gas chromatography and liquid chromatography coupled to mass spectrometry. Nat. Protoc. 6, 1060–1083 (2011).

3. Wang, M. et al. Mass spectrometry searches using MASST. Nat. Biotechnol. 38, 23–26 (2020).

4. Mannochio-Russo, H. et al. The microbiome diversifies long-to short-chain fatty acid-derived N-acyl lipids. Cell 188, 4154–4169.e19 (2025).

5. Fang, X. et al. Gastrointestinal Surgery for Inflammatory Bowel Disease Persistently Lowers Microbiome and Metabolome Diversity. Inflamm. Bowel Dis. 27, 603–616 (2020).

6. Kvitne, K. E. et al. Fecal microbial and metabolic signatures in children with very early onset inflammatory bowel disease. Npj Biofilms Microbiomes 12, 33 (2025).

7. Kvitne, K. E. et al. Environmental and maternal imprints on infant gut metabolic development. Cell Host Microbe 33, 2130–2147.e7 (2025).

8. Oosterwegel, M. J. et al. Variability of the Human Serum Metabolome over 3 Months in the EXPOsOMICS Personal Exposure Monitoring Study. Environ. Sci. Technol. 57, 12752– 12759 (2023).

9. Lee, K., Le, D., Woo, S., Lee, M. & Kang, K. B. A comparative study of chemical variations and antioxidant activities in three Osmanthus taxa across different plant parts, seasons, and species. BMC Plant Biol. https://doi.org/10.1186/s12870-026-09878-9 (2026) doi:10.1186/s12870-026-09878-9.

10. Mannochio-Russo, H. et al. Old Meets New: Mass Spectrometry-Based Untargeted Metabolomics Reveals Unusual Larvicidal Nitropropanoyl Glycosides from the Leaves of Heteropterys umbellata. J. Nat. Prod. 86, 621–632 (2023).

11. Lette, E. D. et al. Detecting Sex-Related Changes to the Metabolome of a Critically Endangered Freshwater Crayfish During the Mating Season. Front. Mol. Biosci. 8, (2021).

12. Sparagon, W. J. et al. Fine scale transitions of the microbiota and metabolome along the gastrointestinal tract of herbivorous fishes. *Anim*. Microbiome 4, 33 (2022).

13. Mannochio-Russo, H. et al. Microbiomes and metabolomes of dominant coral reef primary producers illustrate a potential role for immunolipids in marine symbioses. *Commun*. Biol. 6, 896 (2023).

14. Heath, H. HH Analysis: Fine scale transitions of the metabolome along the gastrointestinal tract of herbivorous fishes. (2026) doi:10.5281/zenodo.24480137.

15. Shin, Y. et al. The Everything Bagel Feature Finder: Ultra-fast automated feature finding for untargeted metabolomics. 2026.08.17.744735 Preprint at 10.64898/2026.08.17.744735 (2026).

16. Search MADDIE: Metabolomics Assessment, Data processing, Discovery, Interpretation, and Education. *Zenodo* https://zenodo.org/communities/ai_bio_skillset_hheath/records.

17. Hall, B. et al. BilR is a gut microbial enzyme that reduces bilirubin to urobilinogen. Nat. Microbiol. 9, 173–184 (2024).

18. Patel, L. LP Analysis: Very early onset inflammatory bowel disease. (2026) doi:10.5281/zenodo.24731588.

19. Sabti, O. et al. Disrupted terminal bilirubin catabolism links Lachnospiraceae depletion to inflammatory bowel disease. Front. Microbiol. 17, 1871609 (2026).

20. Broadhurst, D. broadhurstdavid/QC-MXP: QC:MXP version 3.2. Zenodo 10.5281/zenodo.22037438 (2026).

21. Wang, M. et al. Sharing and community curation of mass spectrometry data with Global Natural Products Social Molecular Networking. Nat. Biotechnol. 34, 828–837 (2016).

22. Nothias, L.-F. et al. Feature-based molecular networking in the GNPS analysis environment. Nat. Methods 17, 905–908 (2020).

23. Damiani, T. et al. A universal language for finding mass spectrometry data patterns. Nat. Methods 22, 1247–1254 (2025).

24. Mohanty, I. et al. MS/MS Mass Spectrometry Filtering Tree for Bile Acid Regio-and Stereoisomer Annotation. Anal. Chem. 98, 4571–4584 (2026).

25. Zuffa, S. et al. microbeMASST: a taxonomically informed mass spectrometry search tool for microbial metabolomics data. Nat. Microbiol. 9, 336–345 (2024).

26. Zuffa, S. et al. A Multi-Organ Murine Metabolomics Atlas Reveals Molecular Dysregulations in Alzheimer’s Disease. 2025.04.28.651123 Preprint at 10.1101/2025.04.28.651123 (2025).

27. Wang, M. et al. Mass spectrometry searches using MASST. Nat. Biotechnol. 38, 23–26 (2020).

28. Zhao, H. N. et al. A resource to empirically establish drug exposure records directly from untargeted metabolomics data. Nat. Commun. 16, 10600 (2025).

29. Dorrestein, P., et al. Learning molecular fingerprints of foods to decode dietary intake. Preprint at 10.21203/rs.3.rs-7652253/v1 (2025).

30. Xing, S. et al. Navigating the conjugated metabolome. 2026.02.06.704496 Preprint at 10.64898/2026.02.06.704496 (2026).

31. Korf, A., Schmid, R., Heuckeroth, S. & Pluskal, T. mzmine: Unifying Mass Spectrometry Data Processing. Methods Mol. Biol. 3063, 51–66 (2026).

32. Broadhurst, D. broadhurstdavid/QC-MXP: QC:MXP version 3.2. Zenodo 10.5281/zenodo.22037438 (2026).

33. Schymanski, E. & Neumann, S. The Critical Assessment of Small Molecule Identification (CASMI): Challenges and Solutions. Metabolites 3, 517–538 (2013).

34. Lee, S. et al. BMDMS-NP: A comprehensive ESI-MS/MS spectral library of natural compounds. Phytochemistry 177, 112427 (2020).

35. Moran-Garrido, M., Taha, A. Y., Gaudioso, Á., Ledesma, M. D. & Barbas, C. Development of an Oxylipin Library Using Liquid Chromatography-Ion Mobility Quadrupole Time-of-Flight: Application to Mouse Brain Tissue. Anal. Chem. 97, 3643–3650 (2025).

36. Agongo, J. et al. Quantitative Food Compounds Enable Dietary Ontology Referencing across 500 Foods and Human Plasma. Anal. Chem. 98, 3160–3176 (2026).

37. Bracegirdle, J., Elix, J. A., Mawalagedera, U., Chooi, Y.-H. & Gueidan, C. An expanded database of high-resolution MS/MS spectra for lichen-derived natural products. Sci. Data 12, (2025).

38. Vitale, G. A., et al. Molecular Network and Culture Media Variation Reveal a Complex Metabolic Profile in Pantoea cf. eucrina D2 Associated with an Acidified Marine Sponge. Int. J. Mol. Sci. 21, 6307 (2020).

39. Magny, R. et al. Lipid Annotation by Combination of UHPLC-HRMS (MS), Molecular Networking, and Retention Time Prediction: Application to a Lipidomic Study of In Vitro Models of Dry Eye Disease. Metabolites 10, 225 (2020).

40. Tobias, N. J. et al. Natural product diversity associated with the nematode symbionts Photorhabdus and Xenorhabdus. Nat. Microbiol. 2, 1676–1685 (2017).

41. Janes, J. et al. The ReFRAME library as a comprehensive drug repurposing library and its application to the treatment of cryptosporidiosis. Proc. Natl. Acad. Sci. 115, 10750–10755 (2018).

42. Brungs, C. et al. MSnLib: efficient generation of open multi-stage fragmentation mass spectral libraries. Nat. Methods 22, 2028–2031 (2025).

43. Padilla-González, F. et al. Creation of an Open-Access High-Resolution Tandem Mass Spectral Library of 1000 Food Toxicants. Anal. Chem. 97, 23822–23830 (2025).

44. Ulaszewska, M. M. et al. Urinary metabolomic profiling to identify biomarkers of a flavonoid-rich and flavonoid-poor fruits and vegetables diet in adults: the FLAVURS trial. Metabolomics 12, (2016).

45. Elloumi, A. et al. From MS/MS Library Implementation to Molecular Networks: Exploring Oxylipin Diversity with NEO-MSMS. https://doi.org/10.26434/chemrxiv-2023-561x5-v2 (2023) doi:10.26434/chemrxiv-2023-561x5-v2.

46. Wishart, D. S. et al. HMDB 5.0: the Human Metabolome Database for 2022. Nucleic Acids Res. 50, D622–D631 (2021).

47. Agongo, J. et al. Alkamines reveal a hidden layer of steroid and drug metabolism. https://doi.org/10.64898/2026.05.13.724743 (2026) doi:10.64898/2026.05.13.724743.

48. Mohanty, I. et al. The underappreciated diversity of bile acid modifications. Cell 187, 1801–1818.e20 (2024).

49. Mohanty, I. et al. MS/MS Mass Spectrometry Filtering Tree for Bile Acid Regio-and Stereoisomer Annotation. Anal. Chem. 98, 4571–4584 (2026).

50. Mannochio-Russo, H. et al. The microbiome diversifies long-to short-chain fatty acid-derived N-acyl lipids. Cell 188, 4154–4169.e19 (2025).

51. Mannochio-Russo, H. et al. The Evolving Bileome: A Pan-Repository Landscape of Expanded Bile Acid and Related Steroidal Signatures. 2026.10.10.758218 Preprint at 10.64898/2026.10.10.758218 (2026).

52. Mannochio-Russo, H. et al. Pan-Metabolomics Repository Mapping of the Carnitine Landscape. https://doi.org/10.64898/2026.03.27.714844 (2026) doi:10.64898/2026.03.27.714844.

53. Patan, A. et al. Charting the undiscovered metabolome with synthetic multiplexing implicates ibuprofen-carnitine in myotoxicity. https://doi.org/10.1101/2025.11.18.689170 (2025) doi:10.1101/2025.11.18.689170.

54. Schmid, R. et al. Ion identity molecular networking for mass spectrometry-based metabolomics in the GNPS environment. Nat. Commun. 12, (2021).

55. Bittremieux, W. et al. Open access repository-scale propagated nearest neighbor suspect spectral library for untargeted metabolomics. Nat. Commun. 14, (2023).

56. Xing, S. et al. Navigating the conjugated metabolome. https://doi.org/10.64898/2026.02.06.704496 (2026) doi:10.64898/2026.02.06.704496.

57. Heath, H., de Pessemier, B. & Patel, L. Pediatric IBD Analysis by Three Investigators. (2026) doi:10.5281/zenodo.24517846.

58. Heath, H. Multi-Study IBD Analysis. (2026) doi:10.5281/zenodo.24489401.

